# Structural convergence among VHHs and Fab fragments recognizing the ligand-binding pocket of maltose-binding protein

**DOI:** 10.64898/2026.12.05.771631

**Authors:** Angham M. Ahmed, Henk van Faassen, Reza Saberianfar, Rima Menassa, Greg Hussack, Kevin A. Henry, Cory L. Brooks

## Abstract

Maltose-binding protein (MBP) is widely used as a fusion partner to facilitate recombinant protein expression, purification and characterization. Here, we characterize Mal-VHH, a camelid VHH that recognizes MBP with sub-nanomolar affinity (*K*_D_ = 0.46 ± 0.07 nM). Maltose strongly inhibited Mal-VHH binding to MBP, indicating its epitope may coincide with the carbohydrate binding site. We determined the crystal structure of the Mal-VHH:MBP complex at 2.1 Å resolution. The conformational epitope of Mal-VHH spans both MBP domains, the hinge and the maltose binding pocket. The interface directly overlaps the maltose binding site, with CDR1 and CDR3 interacting with the pocket and producing substantial steric conflict with modeled maltose. Despite targeting the carbohydrate binding pocket, Mal-VHH-bound MBP adopts an apo/open-like conformation, and closed-state structures are incompatible with the observed interface. Comparison with previously characterized MBP-binding VHHs and Fab fragments identified a grouping of epitope bins. Antibodies targeting the open conformation of MBP independently converged on the maltose binding pocket of MBP. These antibodies differed in orientation and paratope composition, suggesting that in this case the ability to bind a recessed, concave epitope is not unique to the VHH architecture. Together, these findings establish Mal-VHH as a high-affinity, maltose-competitive probe of MBP and reveal structural convergence among distinct antibody formats targeting a carbohydrate binding pocket.

## 1. INTRODUCTION

Maltose (maltodextrin) binding protein (MBP) is a periplasmic protein that forms part of the *Escherichia coli* maltodextrin transport system. MBP binds malto-oligosaccharides which then interact with the membrane MalFGK_2_ ATP-binding cassette transporter to cross the cytoplasmic membrane. MBP is a monomeric protein which consists of two globular domains (domain I: residues 1-109, 264-309 and domain II: residues 114-258, 316-370) linked by a hinge (residues 110-113, 259-263 and 310-315) (Spurlino et al., 1991). Each of the domains displays a classic Rossmann fold. Carbohydrate binding occurs at a pocket formed by the interface of the two domains. Upon ligand binding, MBP undergoes a major conformational change, shifting the protein from an open to a closed conformation and completely enveloping the sugar (Sharff et al., 1992; Spurlino et al., 1991). The transition from the open to closed conformation is the result of a large (∼35*°*) bending motion around the hinge (residues 111 and 261) (Sharff et al., 1992). Mechanistically, the unliganded form of MBP is thought to exist in an open conformation; upon ligand binding, the protein transitions to the closed conformation following a classic induced fit mechanism. Alternatively, molecular dynamics simulations of the binding event have suggested that stabilization of the closed state proceeds though a mixed model of conformational selection and induced fit (Mascarenhas and Kästner, 2013). Once bound to MBP, the interactions formed between the protein and maltose or related carbohydrates are extensive, involving 12-14 direct hydrogen bonds as well as numerous aromatic stacking interactions (Quiocho et al., 1997).

Outside of its role in bacterial physiology and carbohydrate metabolism, MBP is a popular fusion tag for recombinant protein production in *E. coli*. The popularity of the tag stems in part from its noteworthy ability to promote soluble protein production, in many cases alleviating accumulation of the recombinant fusion protein in inclusion bodies (Waugh, 2016a). Affinity purification of MBP fusion proteins is easily performed with an affinity matrix composed of amylose using the disaccharide maltose for elution (Ferenci and Klotz, 1978). In addition to MBP’s utility for enhancing the solubility and aiding purification of fusion partners, the tag has also emerged as a relatively popular approach for chaperone-assisted protein crystallization (Waugh, 2016b).

Given the popularity of MBP as a fusion partner, the development of high-affinity, easy to produce proteins which bind MBP is desirable for a variety of applications including alternative affinity purification matrices, immunodetection, affinity capture and facilitating chaperone-assisted crystallization. Single-domain antibodies (VHHs, nanobodies) derived from the heavy-chain-only antibody repertoire of camelids have emerged as a potent class of protein binders for a wide variety of applications (Muyldermans, 2021). VHHs have a variety of biophysical properties that make them highly desirable as protein binding agents. They are small (∼12-15 kDa), readily produced in *E. coli*, high affinity, and are highly stable. Furthermore, in some instances they can access epitopes regarded as difficult to reach by traditional antibody formats (Muyldermans, 2013). Following immunization with a MBP fusion protein (Saberianfar et al., 2019), we discovered a high affinity VHH that binds MBP, Mal-VHH. Herein, we describe the structural basis of the interaction between Mal-VHH and MBP.

## 2. MATERIALS AND METHODS

### 2.1 Mal-VHH discovery *via* direct selection of MBP-specific B cells from PBMCs

The MBP-Int277 fusion protein was expressed in *E. coli* BL21(DE3) cells and purified using amylose affinity chromatography as described previously (Saberianfar et al., 2019). A llama was immunized with MBP-Int277 five times (days 0, 21, 28, 35 and 42; 0.2 mg emulsified in complete Freund’s adjuvant for priming and incomplete Freund’s adjuvant for boosts) under protocols approved by the National Research Council Canada Animal Care Committee and in accordance with the guidelines set out in the OMAFRA Animals for Research Act, R.S.O. 1990, c. A.22. Serum polyclonal antibody responses against MBP-Int277 were monitored using indirect ELISA and PMBCs were isolated by density gradient centrifugation (Baral et al., 2013). PBMCs were positively selected in triplicate against both MBP-277- and ovalbumin-coupled Dynabeads^TM^ M-270 Epoxy (Thermo Fisher Scientific, Waltham, USA), then total RNA was extracted from bound cells and reverse transcribed into cDNA as previously described (Lowden et al., 2023). Rearranged and expressed VHH genes were PCR-amplified from each sample and the resulting barcoded amplicon libraries were sequenced using a 500-cycle Reagent Kit V2 on a Illumina MiSeq instrument. MBP-Int277-specific VHHs were identified based on sequence enrichment among MBP-Int277-selected cells, but not among mock-selected cells, compared with the input unselected PBMCs.

### 2.2 Expression and purification of Mal-VHH, MBP-Int277 and MBP

The coding sequence of Mal-VHH was cloned into pET22b in-frame with either a C-terminal His_6_ tag alone or an AviTag followed by a His_6_ tag. VHH proteins were expressed in *E. coli* BL21(DE3) cells (overnight induction, 0.1 mM IPTG, 30 *°*C) and purified by periplasmic extraction and immobilized metal affinity chromatography (IMAC) as previously described (Huh et al., 2014). AviTagged VHH was biotinylated using an *In Vitro* Biotinylation Kit (with BirA tagless enzyme; BPS Bioscience, San Diego, USA) following the manufacturer’s instructions. A DNA sequence encoding the C-terminal 277 residues of *E. coli* intimin (Int277) was cloned into pMAL-p5X in-frame with N-terminal His_6_-MBP tags and separated by a TEV protease cleavage site. MBP-Int277 was digested with TEV protease using a TEV:MBP-Int277 1:50 (w/w) ratio and digested overnight at 4 *°*C in TEV digestion buffer (50 mM, 0.5 mM EDTA, 1 mM DTT) and MBP separated from Int277 using amylose affinity chromatography. The coding sequence of MBP was cloned into pET28a in-frame with a N-terminal His_6_ tag, then the protein was expressed in BL21(DE3) cells (4 h induction, 0.4 mM IPTG, 35 *°*C) and purified by IMAC.

### 2.3 Analytical size exclusion chromatography (SEC)

Analytical SEC was carried out using an ENrich^TM^ SEC 70 10 × 300 gel filtration column (Bio-Rad Laboratories, Hercules, USA) connected to an NGC Quest Chromatography System (Bio-Rad Laboratories). The column was equilibrated with 20 mM Tris, pH 8.0, containing 0.15 M NaCl. Mal-VHH, Int277, MBP-Int277, MBP and VHH:antigen complexes (Mal-VHH:Int277, Mal-VHH:MBP-Int277, Mal-VHH-MBP all mixed at 2:1 molar ratio) (200 μL at 1 mg/mL total protein) were injected onto the column at a flow rate of 1 mL/min. The retention volumes of the peaks were determined using ChromLab Software (Bio-Rad Laboratories).

### 2.4 ELISA

Binding of Mal-VHH to MBP-Int277, Int277 and MBP was assessed by indirect ELISA as previously described (Henry et al., 2016). Briefly, wells of 96-well microtiter plates were coated overnight at 4 *°*C with 100 ng of each protein in 35 μL of phosphate-buffered saline (PBS), pH 7.4. The next day, wells were blocked with PBS containing 5% (w/v) non-fat dry milk and then titrated Mal-VHH was added in 35 μL of PBS containing 1% (w/v) bovine serum albumin (BSA) and 0.1% (v/v) Tween-20. After washing, bound Mal-VHH was detected using HRP-conjugated rabbit anti-His_6_ antibody (1:5,000 dilution in PBS containing 1% BSA and 0.1% Tween-20). Following a final wash, tetramethylbenzidine substrate was added and absorbance was measured using a Multiskan^TM^ FC photometer (Thermo Fisher Scientific).

### 2.5 Surface plasmon resonance (SPR)

#### 2.5.1 Nicoya Alto digital SPR system

All digital SPR experiments were carried out on a 16-channel Alto instrument (Nicoya Lifesciences, Kitchener, Canada) at 25 *°*C. For affinity measurements, streptavidin (20 µg/mL in 10 mM sodium acetate, pH 5.0) was immobilized (approximately 2,500 response units; RU) on 16-Channel Carboxyl Cartridges (Nicoya Lifesciences, KC-CBX-CMD-16). Avi-tagged, biotinylated Mal-VHH (1 µg/mL in running buffer (PBS, pH 7.4, containing 5 mM EDTA and 0.5% Tween-20) was captured to a density of 25-35 RU on each of four independent sensors. Two overlapping MBP analyte concentration series were used (0.412-33.3 nM and 0.247–20 nM) in single cycle kinetics (SCK) mode with a 240 s association period for each MBP concentration followed by a 1800 s dissociation. Regeneration was carried out using 10 mM glycine, pH 2.0, and buffer blanks were carried out at the start and end of the kinetics run. An ethanolamine-blocked channel served as a reference and sensorgrams were baseline corrected before analysis. Mean ± standard deviation (SD) affinity and kinetic constants were calculated by fitting to a 1:1 interaction model.

For maltose inhibition assays, streptavidin (20 µg/mL) was immobilized as above and then AviTagged, biotinylated Mal-VHH (2 µg/mL) was captured to a density of approximately 100 RU. MBP (100 nM) was preincubated overnight at 4 *°*C with maltose at final concentrations of 0, 0.25, 0.5, 1, 5, 25, or 125 µM. The mixtures were diluted in running buffer containing maltose to produce a MBP concentration series (0.412, 1.23, 3.70, 11.1 and 33.3 nM) in SCK mode with a 240 s association period for each MBP concentration followed by a 1200 s dissociation. To calculate the maltose IC_50_, binding responses were extracted from the final 50 s of the association phases from the 11.1 nM and 33.3 nM MBP titration concentrations in the SCK sensorgrams. Percent inhibition was calculated independently at each MBP concentration (n=3 replicates) as:

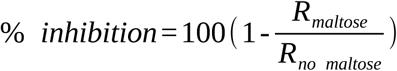

where *R*_maltose_ is the response measured in the presence of the indicated maltose concentration and *R*_no maltose_ is the response measured in the absence of maltose. Maltose *IC*_50_ values were determined by nonlinear regression of percent inhibition against maltose concentration using a four-parameter logistic model in GraphPad Prism 11 (GraphPad Software, San Diego, USA).

#### 2.5.2 Biacore T200 SPR system

All conventional SPR experiments were carried out on a Biacore T200 instrument (Cytiva, Marlborough, USA) at 25 *°*C, pH 7.4. Ethanolamine-blocked flow cells served as reference surfaces. All surfaces were regenerated using 10 mM glycine, pH 1.5. For affinity and kinetic measurements, MBP-Int277 (1492 RU) and MBP-E6 (773 RU; (Togtema et al., 2019) were immobilized on a CM5 sensor chip (Cytiva) in 10 mM acetate, pH 4.5. Mal-VHH (0.25-10 nM) was flowed over the surfaces in HBS-EP buffer (10 mM HEPES, 150 mM NaCl, 3 mM EDTA 0.005% (v/v) Tween 20, pH 7.4) with flow rates of 40 µL/min, contact times of 300 s and dissociation times of 900 s. Reference-subtracted data from SCK analysis were fit to a 1:1 binding model in BIAevaluation software version 3.2 (Cytiva).

For maltose competition assays, a high-density MBP-Int277 surface (18,797 RU) was immobilized on a CM7S sensor chip (Cytiva) in 10 mM acetate, pH 4.0. Coinjection experiments were performed using two 600 s injections with flow rates of 10 µL/min. First, either HBS-EP buffer alone or containing VHHs (Mal-VHH or VHH3 (Saberianfar et al., 2019), both 200 nM) were injected. Second, either maltose alone (30 µM) was injected or mixtures of maltose (30 µM) with each VHH (200 nM) were coinjected.

### 2.6 Crystallization, X-ray data collection, structure determination and refinement

The crystallization screen of the Mal-VHH:MBP complex (11 mg/mL, v/v) was performed with PACT Premier and JCSG-Plus (Molecular Dimensions, Sheffield, UK) using the hanging drop vapor diffusion method in 24-well plates (Hampton Research, Aliso Viejo, USA). The plates were sealed and placed in a low temperature incubator and monitored for crystal growth. High-quality crystals formed in the screen plates under two conditions: 0.2 M LiCl_2_, 0.1 M Tris, pH 8.0, 20% (v/v) PEG 6000 and 0.2 M LiCl_2_, 0.1 M sodium acetate, pH 5.0, 20% PEG 6000. Crystals were cryopreserved in the crystallization mother liquor supplemented with glycerol (25% v/v) and flash frozen in liquid nitrogen. Data were collected at the Stanford Synchrotron Radiation Lightsource (SSRL), beamline 12-2 (Menlo Park, USA).

X-ray diffraction data were processed using Xia2 (Winter et al., 2013). The structure of Mal-VHH was solved by molecular replacement using Phaser as implemented in Phenix (Liebschner et al., 2019) using the open conformation of MBP (PDB code 1OMP; Spurlino et al., 1991) and chain G from the structure of a VHH in complex with Shiga toxin 2e (PDB code 4P2C, Lo et al., 2014) as search models. The structure was refined using Phenix and the model fit using Coot (Casañal et al., 2020). Final model and X-ray data statistics are given in **Table I**.

**Table I.** Data collection and refinement statistics.

| **Parameter** | **Mal-VHH in complex with MBP** |
|---|---|
| Resolution range (Å) | 40.93-2.1 (2.18 – 2.1) |
| Unit cell (a,b,c (Å); α,β,γ (°)) | 63.65, 81.87, 103.48; 90,90,90 |
| Spacegroup | P2<sub>1</sub>2<sub>1</sub>2<sub>1</sub> |
| Total reflections | 335186 (30288) |
| Unique reflections | 31252 (2985) |
| Multiplicity | 10.7 (10.1) |
| Completeness (%) | 96.82 (94.30) |
| Mean I/σI | 19.35 (4.56) |
| Wilson B-factor | 20.65 |
| R<sub>merge</sub> | 0.078 (0.202) |
| CC1/2 | 0.998 (0.984) |
| R<sub>work</sub>/R<sub>free</sub> (%) | 16.90/20.28 |
| Number of non-hydrogen atoms | 4066 |
| Macromolecules | 3634 |
| Solvent | 432 |
| R.M.S. bonds (Å) | 0.002 |
| R.M.S. angles (°) | 0.47 |
| Ramachandran favoured (%) | 97.93 |
| Ramachandran allowed (%) | 2.07 |
| Ramachandran outliers (%) | 0 |
| Clashscore | 0.85 |
| Average B-factor | 22.75 |
| Macromolecules | 21.89 |
| Solvent | 30.02 |
| TLS groups | 14 |

### 2.7 Structural and comparative analyses

Protein interfaces were analyzed using PDBe PISA (Krissinel and Henrick, 2007). Epitope and paratope residues were defined by positive PISA-reported buried surface area, and interface area was calculated as the mean burial of the two partners. Hydrogen bonds and salt bridges were also determined using PISA. Complementarity determining region (CDR) loops were defined using IMGT definitions (Lefranc et al., 2005) although residue labels retained coordinate numbering.

MBP residues were standardized to 1OMP chain A by global sequence alignment (match +2, mismatch −1, gap −2), retaining original residue identifiers and insertion codes. Structural alignments used least-squares Kabsch fitting of sequence-matched Cα atoms present in both structures. Carbohydrate-bound structures 1ANF, 3MBP and 4MBP were aligned to Mal-VHH-bound MBP using whole-MBP, N-terminal-domain (residues 1–109 and 264–309) or C-terminal-domain (114–258 and 316–370) selections. The resulting transformations were applied to the carbohydrates without docking or energy minimization. Direct carbohydrate-contacting residues were defined by having a distance ≤3.6 Å. The broader pocket surrounding the carbohydrate was defined to include residues within 4.5 Å. Modeled carbohydrate–Mal-VHH clashes were defined by van der Waals overlap ≥0.4 Å, using radii of 1.70, 1.55, 1.52 and 1.80 Å for C, N, O and S/P, respectively (other elements: 1.70 Å). Additionally, distances <2.0 Å were classified as overlaps. Clashing atom pairs and unique Mal-VHH residues were counted separately. For closed-state MBP compatibility, each transformed MBP heavy atom was compared with its nearest Mal-VHH atom with distances <2.5 and <2.2 Å defined as serious and hard clashes, respectively.

Structural comparisons for the Mal-VHH:MBP interaction included PDB codes 5M13, 5M14, 5M15, 5BK1, 5BK2, 5BJZ, 3PGF, 7JTR and 9TY2. Epitopes were calculated from PISA-defined interface residues and the number of shared MBP epitope residues determined. Jaccard similarity was defined as the number of shared epitope residues divided by the number of distinct residues in either epitope.

## 3. RESULTS

### 3.1 Mal-VHH specifically binds MBP and not Int-277

Prior to embarking on any X-ray crystallography screening campaign, we routinely employ analytical SEC prior to crystal screening in order to confirm formation of stable protein-protein complexes (Ahmed and Brooks, 2022; King et al., 2018). When Mal-VHH and Int277 were co-incubated and injected onto the analytical SEC column, the proteins eluted as two distinct peaks, identical in retention volumes to the injections of Int277 alone and VHH alone (**Figure 1A**). Had the proteins formed a stable complex, the expected chromatogram would have displayed a decrease in retention volume associated with complex formation. However, when Mal-VHH was co-incubated with the MBP-Int277 fusion protein the resulting analytical SEC chromatogram resulted in a shift in retention volume for the complexed proteins compared to the controls, indicating that Mal-VHH does bind MBP-Int277 (**Figure 1B**). A similar shift in retention volume was observed for Mal-VHH complexed with MBP (**Figure 1C**), suggesting that the VHH bound MBP alone. The specificity of Mal-VHH for MBP and not Int277 was also confirmed by ELISA (**Fig. S1**).

**Figure 1.**
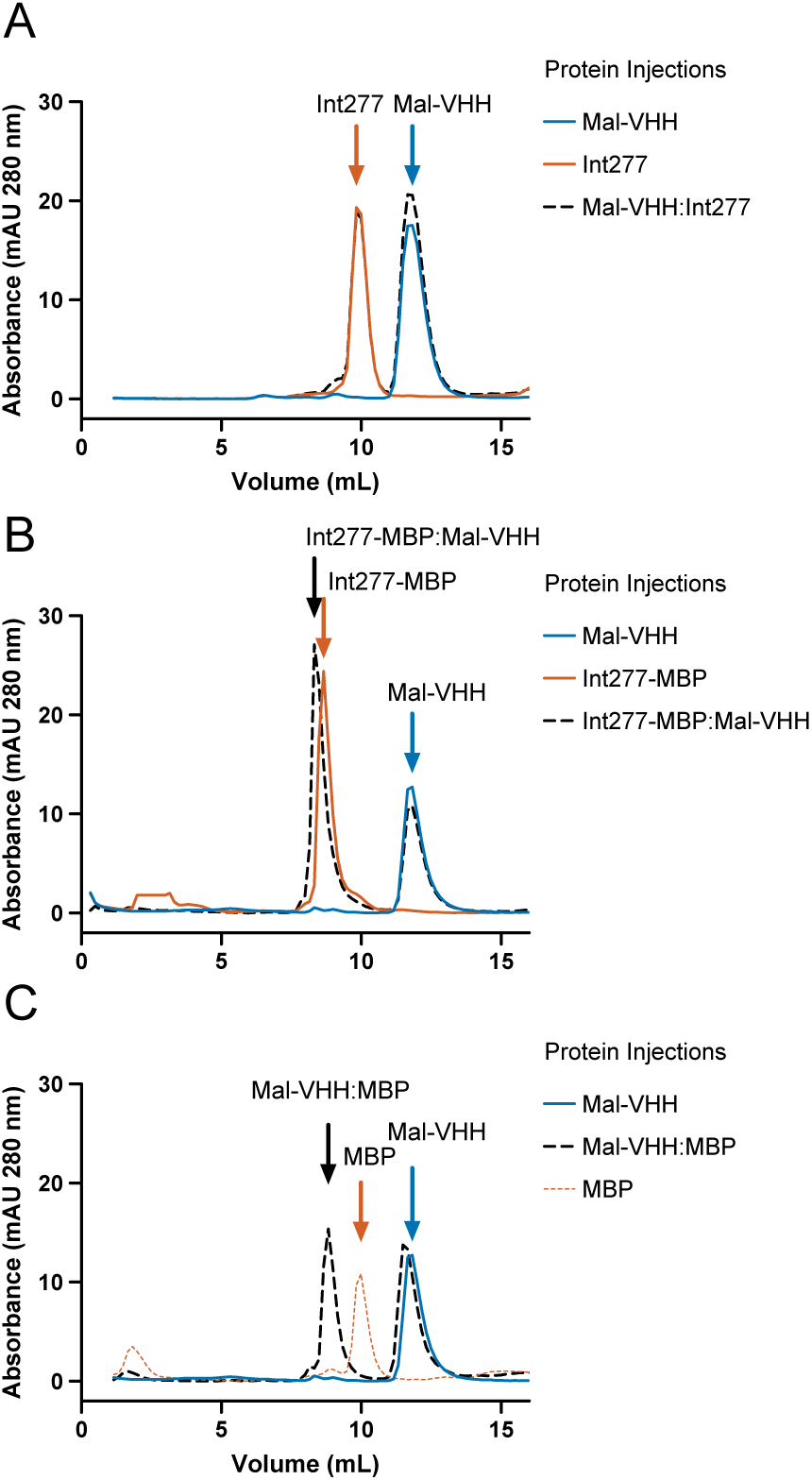
Mal-VHH binds MBP rather than Int277 in the MBP-Int277 fusion protein. Analytical size-exclusion chromatography profiles of Mal-VHH and the indicated proteins injected individually or after preincubation at a 2:1 Mal-VHH:MBP molar ratio. (A) The mixture of Mal-VHH and Int277 eluted as separate peaks corresponding to the individual proteins, indicating that Mal-VHH does not form a stable complex with Int277. (B) Mixing Mal-VHH with the MBP-Int277 fusion produced an earlier-eluting peak consistent with complex formation. (C) Mixing Mal-VHH with purified MBP similarly produced an earlier-eluting complex peak, demonstrating that Mal-VHH recognizes the MBP component of the fusion protein. Samples (200 μL at 1 mg/mL) were separated on an ENrich ^TM^ SEC 70 10 × 300 gel filtration column equilibrated with 20 mM Tris, pH 8.0, containing 150 mM NaCl at a flow rate of 1 mL/min. Elution was monitored by absorbance at 280 nm. Arrows indicate the peak positions of the labeled species.

### 3.2 Mal-VHH binds MBP with sub-nanomolar affinity

Having established that Mal-VHH binds MBP, we employed SPR to determine the affinity and kinetics of the interaction between the VHH and MBP. Single-cycle kinetic measurements demonstrated sub-nanomolar interactions between Mal-VHH and MBP (**Figure 2A**), MBP-Int277 (**Figure 2B**) and an irrelevant MBP fusion protein (**Figure 2C**). Across four Mal-VHH surfaces and using two overlapping MBP concentration series, digital SPR experiments produced *k*_a_ of 2.9 *±* 0.1 × 10^5^ M^-1^s^-1^, *k*_d_ of 1.3 *±* 0.2 × 10^-4^ s^-1^ and *K*_D_ of 0.46 *±* 0.07 nM, while conventional SPR experiments produced *k*_a_ of 5.0 × 10^5^ - 8.6 × 10^5^ M^-1^s^-1^, *k*_d_ of 8.8 × 10^-5^ – 1.3 × 10^-4^ s^-1^ and *K*_D_ of 0.10 to 0.25 nM.

**Figure 2.**
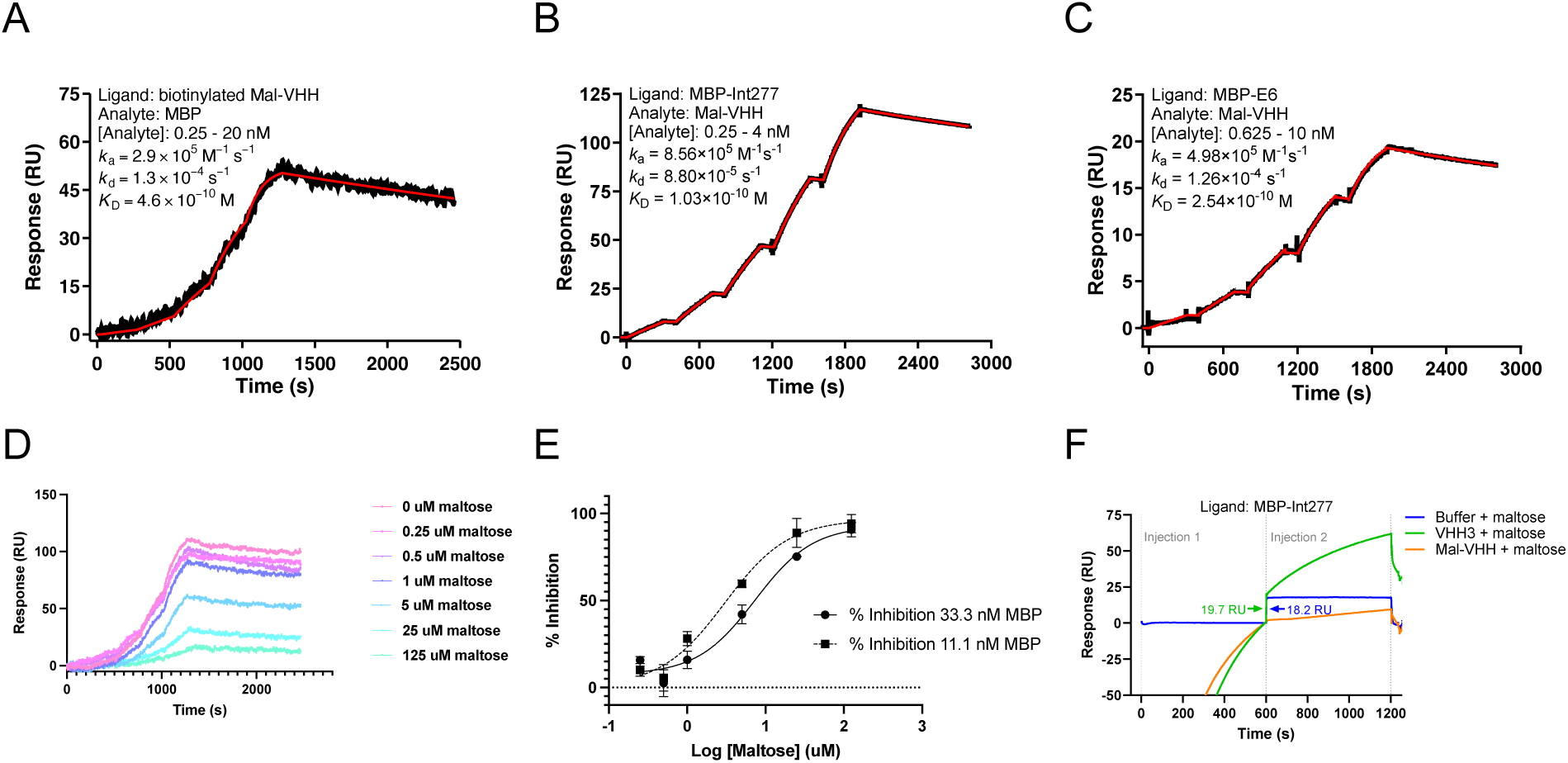
Mal-VHH binds MBP with subnanomolar affinity and is inhibited by maltose. (A) Single-cycle kinetics (SCK) digital surface plasmon resonance (SPR) sensorgram of MBP binding to streptavidin-captured biotinylated Mal-VHH. MBP (0.25, 0.75, 2.22, 6.67 and 20 nM) was injected over the surface. The experimental response is shown in black and the global fit to a 1:1 Langmuir interaction model is shown in red. (B) SCK conventional SPR sensorgram of Mal-VHH (0.25-4 nM) binding to MBP-Int277. Black line shows data and red line shows fit to a 1:1 binding model. (C) SCK conventional SPR sensorgram of Mal-VHH (0.625-10 nM) binding to MBP-E6. Black line shows data and red line shows fit to a 1:1 binding model. (D) SCK digital SPR sensorgrams showing inhibition of MBP binding to streptavidin-captured Mal-VHH by maltose. MBP (100 nM) was preincubated with 0, 0.25, 0.5, 1, 5, 25 or 125 µM maltose and then MBP (0.412, 1.23, 3.70, 11.1 and 33.3 nM) was injected over the surface. Increasing maltose concentrations progressively reduced the binding response. The seven maltose concentrations corresponding to the traces are indicated in the panel. (E) Maltose concentration–response curves calculated from binding responses at 11.1 and 33.3 nM MBP. Responses were averaged over the final 50 s of the corresponding association step and converted to percent inhibition relative to the maltose-free control. Data from three replicate measurements were fit by nonlinear regression using a four-parameter logistic model. (F) Conventional SPR coinjection experiment showing inhibition of Mal-VHH binding, but not of anti-intimin VHH3 binding, to MBP-Int277 in the presence of maltose. The first injection consisted of buffer alone or each VHH (200 nM). The second injection consisted of maltose (30 µM) alone or in combination with each VHH (200 nM). Note that the baseline was set to zero at the end of injection 1 at t = 600 s. Binding by Mal-VHH to MBP-Int277 in the first injection impedes maltose binding in the second injection, and the presence of maltose in the second injection impedes further binding by Mal-VHH, but not by VHH3.

### 3.3 Maltose inhibits the interaction of Mal-VHH with MBP

Given that VHHs have been observed to bind to protein cavities and pockets including enzyme active sites (De Genst et al., 2006; Desmyter et al., 1996) we hypothesized that the epitope of Mal-VHH may overlap with the MBP carbohydrate binding site. To this end, we carried out a digital SPR-based maltose inhibition experiment. Preincubation of MBP with maltose produced a concentration-dependent reduction in MBP binding to immobilized Mal-VHH (**Figure 2D**). At 125 µM maltose, binding was reduced by approximately 90% relative to the maltose-free control, although a small residual response remained. *IC_50_* values were then calculated from the resultant sigmoidal maltose concentration response curves (**Figure 2E**). The *IC_50_* values were 3.0 µM maltose for the 11.1 nM MBP injections and 7.3 µM maltose for the 33.3 nM MBP injections, both of which are within the same order of magnitude as the reported *K*_D_ of MBP for maltose (1-2 µM) (Telmer and Shilton, 2003). Competition experiments using conventional SPR also showed that maltose inhibited binding to MBP-Int277 by Mal-VHH, but not by the intimin-specific VHH3 (**Figure 2F**). Together, these data demonstrated that maltose inhibited the interaction of Mal-VHH with MBP in a concentration dependent manner, supporting the hypothesis that Mal-VHH binds to the carbohydrate binding pocket of MBP.

### 3.4 Structure of Mal-VHH in complex with MBP reveals a conformational epitope that spans the interdomain pocket

The structure of Mal-VHH was solved in complex with MBP to a resolution of 2.1 Å (**Table I**). The protein complex contains one MBP molecule (chain A) and one VHH molecule (chain B) in the asymmetric unit (**Figure 3A**). MBP in the Mal-VHH complex adopts an open-like conformation. Superimposition of ligand-free open MBP (PDB 1OMP) resulted in a Cα root mean square deviation (RMSD) of 0.78 Å, whereas a much greater deviation was observed for the superimposition with the maltose-bound closed MBP (PDB 1ANF; Cα RMSD, 3.72 Å). There was no evidence for maltodextrin or maltose ligands in the MBP binding site. Consistent with the SPR data, the crystal structure showed Mal-VHH bound across the interdomain pocket of MBP where carbohydrate binding occurs. All 32 CDR residues in the VHH structure were modeled at full occupancy without alternate conformations or residue-level RSRZ outliers.

**Figure 3.**
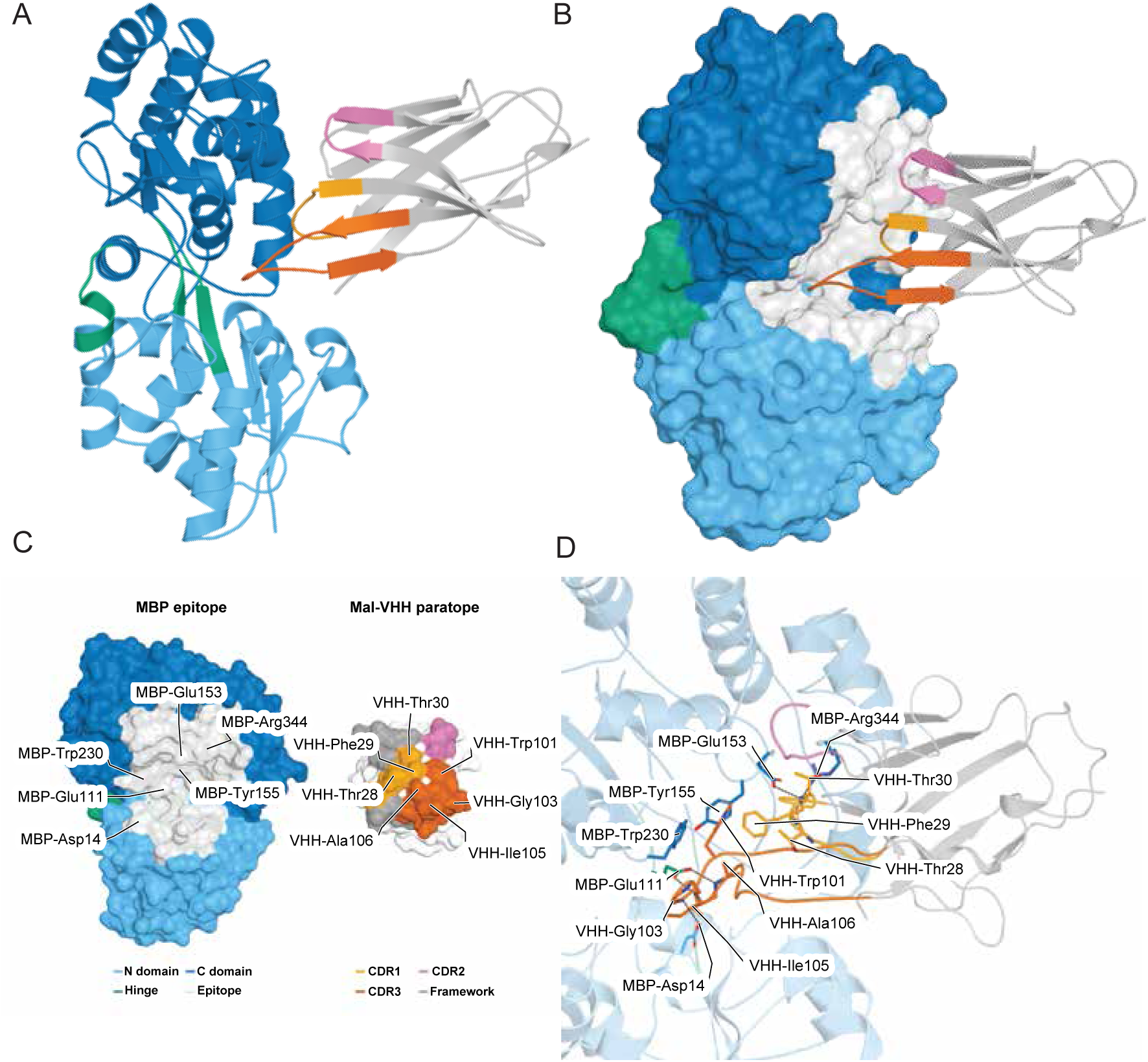
Structural organization and molecular interactions at the Mal-VHH:MBP interface. (A) Overall structure of the Mal-VHH:MBP complex. MBP is colored by structural region (N-terminal domain, light blue; C-terminal domain, dark blue; hinge, teal), and Mal-VHH is shown in gray with CDR1, CDR2 and CDR3 in orange, purple and vermillion, respectively. (B) Surface representation of MBP highlighting the Mal-VHH epitope in light gray, which spans the interdomain pocket and ligand-binding region. (C) Open-book surface views of the MBP epitope and Mal-VHH paratope. The binding partners are separated and rotated to expose their contacting surfaces and are shown at the same molecular scale. The MBP N-terminal domain, C-terminal domain and hinge are colored sky blue, deep blue and teal, respectively, with the epitope highlighted in light gray. On Mal-VHH, interfacial residues belonging to CDR1, CDR2 and CDR3 are colored orange, purple and vermillion, respectively. Interfacial framework residues are gray and the remaining VHH surface is white. Representative residues spanning the epitope and paratope are labelled to provide context for the interaction. (D) Representative contacts illustrating the overlap between Mal-VHH recognition and the MBP maltose-binding site. Residues were selected because their MBP partners directly contact maltose or line the surrounding carbohydrate-binding pocket, highlighting how CDR1 and CDR3 engage this functional surface through polar interactions and aromatic packing. Subdued cartoons and continuous CDR traces provide structural context. Selected side chains and backbone atoms are shown as sticks, with carbon atoms colored by MBP domain or VHH CDR, oxygen atoms in red and nitrogen atoms in blue. Dashed gray lines indicate selected PISA-identified hydrogen bonds: MBP Asp14–VHH Gly103, MBP Glu111–VHH Ile105/Ala106, MBP Glu153– VHH Thr30 and MBP Arg344–VHH Thr28. Packing contacts involving MBP Tyr155–VHH Phe29 and MBP Trp230– VHH Trp101 are also shown. Labels are prefixed with MBP or VHH to distinguish the binding partners, and solid black leader lines connect labels to the corresponding residues.

The epitope of Mal-VHH consists of a large surface (1078 Å^2^) that is discontinuous and conformational in nature (**Figure 3B**). A total of 39 MBP residues contribute to the epitope including 14 residues in the N-terminal domain (residues 12-15, 41-45 and 62-66), 20 residues in the C-terminal domain (residues 150-156, 207-212, 230, 330 and 337-349) and 5 residues in the hinge region (residues 110-111 and 260-262). The Mal-VHH:MBP interface is extensive (**Figure 3C**). Analysis using PISA (Krissinel and Henrick, 2007) identified 28 Mal-VHH and 39 MBP residues at the interface between the two proteins. The Mal-VHH paratope is dominated by CDR3, which contributes 618.5 Å^2^ (51.1%) to the VHH buried surface area, although residues from CDR1, CDR2 and the framework regions also participate in binding (**Table S1** and **Figure 3C**).

A network of polar and electrostatic interactions mediate binding of Mal-VHH to each sub-domain region of MBP, many of which are associated with maltose binding (**Figure 3D, Table S1**). Within CDR3, VHH Arg110 forms a prominent electrostatic interaction with MBP Glu44 and also hydrogen bonds with MBP Asn12, while VHH Gly103 contacts MBP Asp14. Farther into the carbohydrate binding pocket, the CDR3 backbone contributes additional interactions with the interdomain hinge as VHH Ile105 and Ala106 form hydrogen bonds with MBP Glu111. CDR1 and CDR2 link the polar interaction network to the MBP C-terminal domain *via* formation of hydrogen bonds between VHH Thr30 and MBP Glu153 and between VHH Ser53 and MBP Asp209. Additional polar interactions are formed between VHH Glu111 and MBP Lys42, VHH Thr28 and MBP Arg344 and VHH framework region residues Asn73 and Ala74 and MBP Gln152 and Thr345.

The polar contacts are complemented by nonpolar and aromatic packing interactions. Trp101 in CDR3 occupies a prominent hydrophobic environment formed by MBP Phe156, Tyr210 and Trp230. Coordinate analysis identified close aromatic contacts between Trp101 and MBP residues Tyr210 and Trp230, including geometries consistent with parallel π-stacking. Additional hydrophobic contacts include CDR1 Phe29 with MBP Tyr155, CDR3 Pro108 with MBP Trp62, CDR3 Ile105 with MBP Ala63 and Leu262, and several contacts involving MBP Ile348. Fourteen water molecules were also positioned within hydrogen-bonding distance of polar atoms from both binding partners, indicating that solvent-mediated contacts may further contribute to the interface.

### 3.5 Mal-VHH directly overlaps the carbohydrate-binding pocket of MBP

Based on initial inspection of the structure, it appeared that Mal-VHH would directly compete with malto-oligosaccharides for the carbohydrate binding pocket of MBP. This hypothesis is strongly supported by the observation that maltose inhibits the binding of Mal-VHH to MBP (**Figure 2**). To determine the extent to which the Mal-VHH epitope overlaps with the carbohydrate-binding site of MBP, we assessed which MBP residues contact the carbohydrate or form the surrounding binding pocket in carbohydrate-bound MBP reference structures (PDB codes 1ANF, maltose; 3MBP, maltotriose; and 4MBP, maltotetraose). Residues within 3.6 Å of a carbohydrate were classified as direct carbohydrate-contact residues (17 residues), whereas residues within 4.5 Å were classified more broadly as carbohydrate-proximal pocket residues (3 additional residues) (**Figure 4A**). These definitions were used to quantify overlap between the Mal-VHH epitope and the MBP ligand-binding pocket. All 20 of these carbohydrate-proximal pocket residues are found within the Mal-VHH epitope, with 73.2% (789.1 Å^2^) of the total epitope buried surface area (1077.8 Å^2^) coming from these 20 carbohydrate-proximal pocket residues (**Figure 4B**). We next modeled the placement of maltose and malto-oligosaccharides within the Mal-VHH:MBP complex by structural superposition. Because Mal-VHH-bound MBP adopts an open-like conformation whereas carbohydrate-bound MBP is closed, a single whole-protein superposition can confound ligand placement with the interdomain motion associated with closure. To account for this, three alignment strategies were evaluated: whole-MBP alignment, N-terminal-domain-anchored alignment and C-terminal-domain-anchored alignment. Following each superposition, the same rotation and translation were applied to the carbohydrate coordinates to model their positions within the Mal-VHH:MBP complex (**Figure 4C**). All three alignment strategies produced direct steric overlap between modeled maltose and Mal-VHH, with Ala106 of CDR3 clashing with maltose in every placement. Together, these results indicate that Mal-VHH, once bound to MBP, occupies the three-dimensional space required for maltose binding.

**Figure 4.**
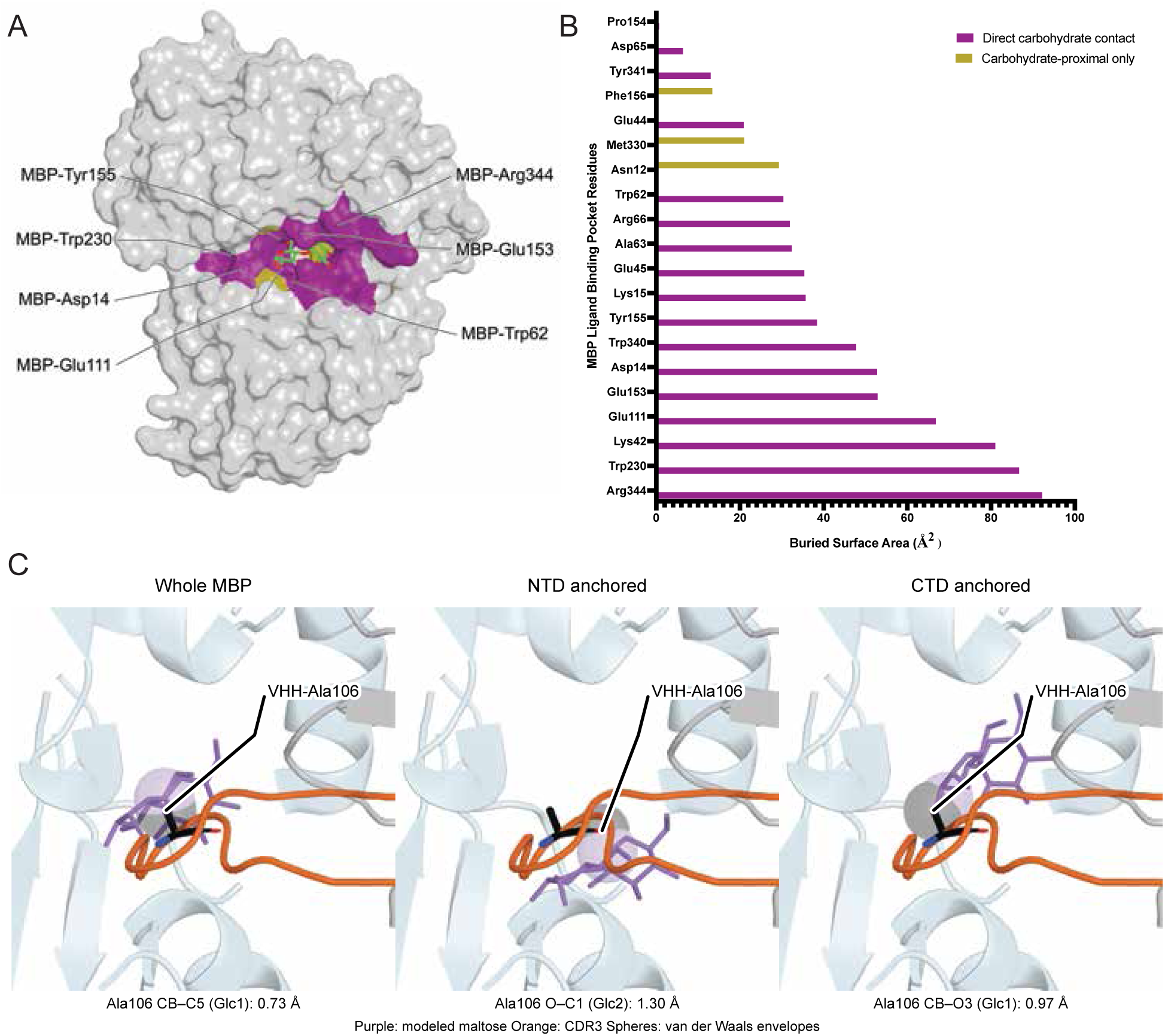
Mal-VHH overlaps the carbohydrate-binding pocket of MBP. **(A)** Carbohydrate binding pocket of MBP was defined using carbohydrate-bound reference structures (PDB codes: 1ANF, maltose; 3MBP, maltotriose; 4MBP, maltotetraose). MBP is shown as a molecular surface. Direct carbohydrate-contacting residues are colored purple and were defined by a minimum distance of ≤3.6 Å from a carbohydrate in at least one reference structure. The broader carbohydrate-proximal region is colored mustard and consists of residues within 4.5 Å in at least one reference structure. Maltose from 1ANF is shown as sticks, with carbon atoms green and oxygen atoms red. Selected MBP residues shared with the Mal-VHH interface are labelled. (B) PISA-derived buried surface area (BSA) contributed by each of these 20 pocket residues upon Mal-VHH binding. Collectively, they contribute 789.1 Å^2^, corresponding to 73.2% of the total MBP-side interface BSA (1,077.8 Å^2^). (C) Modeled steric overlap between maltose and Mal-VHH under three structural alignment strategies. Carbohydrate-bound MBP from 1ANF was superposed onto MBP in the observed Mal-VHH:MBP complex using whole-MBP, N-terminal-domain-anchored or C-terminal-domain-anchored alignment. The rotation and translation were applied to the maltose coordinates. MBP and Mal-VHH cartoons are pale blue and gray, respectively, with CDR3 highlighted in orange. Modeled maltose is shown as purple sticks and VHH-Ala106 is shown as sticks with carbon atoms black, nitrogen blue and oxygen red. Translucent spheres represent the van der Waals envelopes of the closest clashing atom pair. The minimum Ala106 to maltose distances are 0.73, 1.30 and 0.97 Å for whole-MBP, NTD-anchored and CTD-anchored alignments. All three placements produce steric overlap with Ala106.

### 3.6 Comparison with other MBP binding VHHs and Fabs

The Protein Data Bank contains the structures of 10 antibodies in complex with MBP, including VHHs/nanobodies (5, including the structure reported here), Fabs (4) and a single scFv (**Table II**). This collection of structures presents an opportunity to compare MBP binding across a variety of antibody formats and immunization strategies. From this panel of structures, 4 epitope groupings emerge (**Figure 5**, **Table II**). The largest class of structures (which includes Mal-VHH) bind the open configuration of MBP. Interestingly the epitopes all converge on the carbohydrate binding site (interdomain pocket). The other antibodies bind the closed (ligand bound) form of MBP. Two of these structures (one VHH and the scFv) bind a similar epitope in the N-terminal domain, while two Fabs bind an epitope that bridges the N- and C-terminal domains on the face opposite to the carbohydrate binding pocket. Finally, a single Fab binds adjacent to the carbohydrate binding pocket but does not penetrate the pocket.

**Figure 5.**
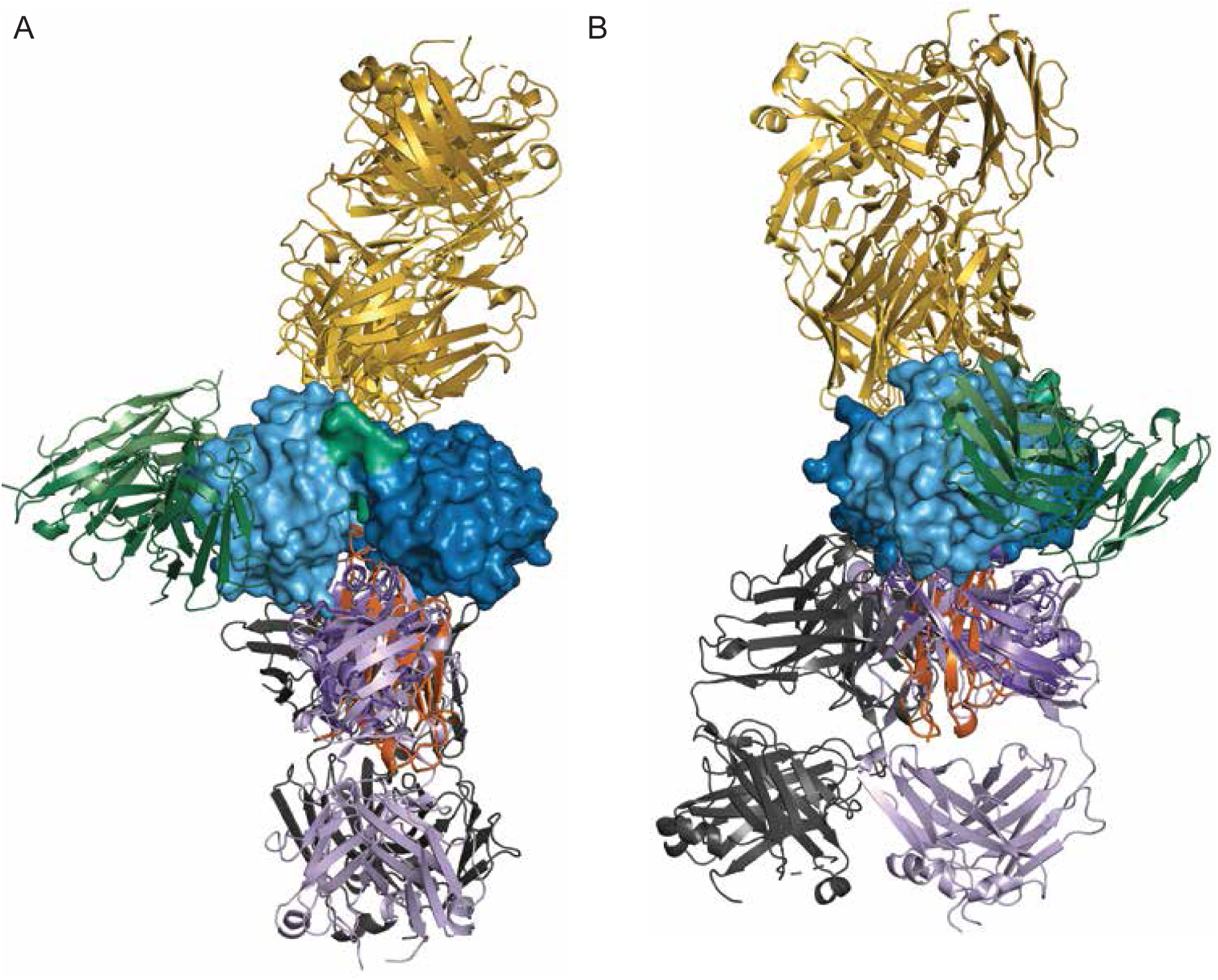
Comparison of Mal-VHH and other antibody binding orientations on MBP. Complexes were superimposed on Mal-VHH-bound MBP using sequence-matched Cα atoms across MBP. (A) Maltose binding pocket facing view. (B) The same superposition rotated 90°. The reference MBP is shown as a surface, with the N-terminal domain in sky blue, C-terminal domain in deep blue and hinge regions in teal. Antibody fragments are shown as cartoon ribbons: Mal-VHH in vermillion; group 1 (5M13, 5M14, 5M15, and 5BK1) in purple shades; group 2 (7JTR and 9TY2) in green shades; group 3 (5BJZ and 3PGF) in gold shades; and 5BK2 in charcoal. Both heavy and light chains are shown for Fabs.

**Table II.** Structural comparison of MBP-binding VHHs and other antibody fragments.

| **Structure** | **Reference** | **Antibody name** | **Format** | **Source** | **MBP state** | **Epitope group** | **Mal-VHH epitope residues shared (%)** | **Jaccard index** |
|---|---|---|---|---|---|---|---|---|
| 40HZ | This study | Mal-VHH | VHH | Immunization | Open | I | 100 | 1.0 |
| 5M13 | (Zimmermann et al., 2018) | Sb_MBP#1 | VHH | Synthetic | Open | I | 67 | 0.60 |
| 5M14 | (Zimmermann et al., 2018) | Sb_MBP#2 | VHH | Synthetic | Open | I | 69 | 0.61 |
| 5M15 | (Zimmermann et al., 2018) | Sb_MBP#3 | VHH | Synthetic | Open | I | 72 | 0.62 |
| 5BK1 | (Mukherjee et al., 2018) | sAB-7O | Fab | Synthetic | Open | I | 77 | 0.68 |
| 7JTR | (Lénon et al., 2021) | B48 | scFv | Immunization | Closed | II | 0 | 0 |
| 9TY2 | (Chinellato et al., 2026) | sdAbCM1 | VHH | Immunization | Closed | II | 0 | 0 |
| 5BJZ | (Mukherjee et al., 2018) | sAB-11M | Fab | Synthetic | Closed | III | 3 | 0.01 |
| 3PGF | (Rizk et al., 2011) | MCS2 | Fab | Synthetic | Closed | III | 8 | 0.04 |
| 5BK2 | (Mukherjee et al., 2018) | sAB-P1 | Fab | Synthetic | Closed | IV | 15 | 0.09 |

From this analysis it is apparent that the interaction of Mal-VHH with MBP is not unique. Rather, the VHH is one member of a larger family of binders that converge on a similar epitope despite differences in antibody format (VHH *vs*. Fab) and discovery method (animal immunization *vs*. synthetic libraries). Synthetic nanobodies (5M13, 5M14 and 5M15) and a synthetic Fab (5BK1) each contacted both MBP domains and their epitopes overlapped with the ligand binding pocket, similar to Mal-VHH. The Mal-VHH epitope was most similar to Fab sAB-70 (5BK1), sharing 30 epitope residues and giving a Jaccard index of 0.682. Synthetic nanobodies Sb_MBP#3, Sb_MBP#2 and Sb_MBP#1 (5M15, 5M14 and 5M13, respectively) were also highly similar giving Jaccard indices >0.6 (**Table II**).

## 4. DISCUSSION

In this study, we characterized Mal-VHH, an immune-derived MBP-specific VHH isolated during selection against a MBP fusion protein. We discovered Mal-VHH by direct selection of surface immunoglobulin-positive B cells within PBMCs on MBP-Int277-coupled magnetic beads. Interestingly, the frequency of Mal-VHH in the overall VHH repertoire was very low (approximately 1:10^6^, at least 1000-fold lower than other clones with similar affinity; (Lowden et al., 2023) and therefore it would not be easily recovered using standard approaches such as phage display due to bias in favor of overrepresented clones in the library. Mal-VHH bound MBP with sub-nanomolar affinity and was strongly inhibited by maltose. The 2.1 Å crystal structure provides a structural basis for these observations, revealing an extensive interface in which Mal-VHH directly occupies much of the MBP carbohydrate-binding pocket. At the same time, Mal-VHH contacts residues from the MBP N-terminal and C-terminal domains and the connecting hinge region, possibly locking the structure into the open state and inhibiting any induced fit or conformational selection by maltose. The observed competition of maltose for VHH binding to MBP seems likely to be the result of a mixture of allosteric/conformational and competitive inhibition.

Dual conformational and competitive inhibition has been previously observed in synthetic antibodies against MBP (Mukherjee et al., 2018). A series of conformation-specific synthetic Fabs against open and closed MBP were generated. One of these Fabs (sAB-7O, PDB code: 5BK1) was described as an open-state specific “endosteric” binder whose epitope lies directly within the maltose-binding pocket (Mukherjee et al., 2018). Fab sAB-7O competes with maltose and stabilizes the open state, while antibodies directed to other surfaces can preferentially stabilize the closed state of MBP or even enhance maltose binding. Mal-VHH appears to represent an independent example of the same binding mode observed in Fab sAB-7O. The high degree of epitope overlaps with Fab sAB-7O along with the cross-domain nature of the Mal-VHH epitope and associated incompatibility with the MBP closed state support a similar binding mode.

A broader lesson that emerged from the structural comparison of all MBP antibody binders in the PDB is the recognition of the same general region of open-state MBP by binders despite different antibody formats and discovery strategies. Mal-VHH, synthetic VHHs (5M13, 5M14 and 5M15) and the Fab sAB-7O (5BK1) all recognized open MBP by contacting both N and C domains and overlap across the carbohydrate-binding pocket. While the epitopes of these binders are not identical and individual structures differ in orientation, they do converge on the same functional surface. The three synthetic anti-MBP VHHs were obtained as part of the development of synthetic nanobody (“sybody”) libraries with different paratope topographies (Zimmermann et al., 2018). Similarly, the synthetic anti-MBP Fab sAB-7O was selected from a synthetic phage display library with the goal of isolating conformation specific Fabs (Mukherjee et al., 2018). In contrast, Mal-VHH originated from an immune VHH repertoire generated by llama immunization with an MBP-containing fusion protein. Unlike synthetic Fab sAB-7O (5BK1) but similar to the synthetic VHHs, the isolation of Mal-VHH used no specific strategy to select binders specific for particular conformations of MBP. The convergence of multiple independently generated antibodies in different formats on this epitope, including binders generated entirely *in vitro* without the use of research animals, may reflect an intrinsic antigenic property of MBP with respect to the vertebrate humoral immune system rather than an immunodominance phenomenon driven by *in vivo* mechanisms. For example, the MBP ligand-binding pocket may represent a particularly favorable antibody-binding region at a biochemical level. The pocket presents a large surface spanning both MBP domains and contains numerous aromatic, polar, and charged residues required for carbohydrate binding.

A frequently cited property of camelid VHHs is their ability to recognize recessed protein cavities including enzyme active-sites more effectively than conventional antibodies. Such claims largely stem from early VHH structures which demonstrated an extended CDR3 protruding from the antibody surface and penetrating into enzyme active sites (Desmyter et al., 1996). The strongest evidence for this hypothesis comes from studies of the camelid antibody response to hen egg-white lysozyme, in which multiple VHHs converged on the substrate-binding site and inserted CDR loops into this cavity (De Genst et al., 2006). However, subsequent structural analyses using larger data sets have revealed a more nuanced picture.

Early efforts to compare large sets of antibody–antigen structures suggested that VHHs preferentially recognize more concave, rigid and conserved epitopes than conventional antibodies (Zavrtanik et al., 2018). However, subsequent analyses of larger structural datasets indicate that the differences in epitope accessibility between VHHs and conventional antibodies are relatively modest and there is indeed substantial overlap in the types of epitopes recognized both classes of antibody (Gordon et al., 2023). Although VHH CDR3 loops are modestly longer than those of VH domains derived from human conventional antibodies, the difference is smaller compared with CDR3 length variation across the conventional antibody repertoires of different species (*e.g.*, human *vs*. mouse). Thus, preferential recognition of concave epitopes does not appear to be explained simply by increased CDR3 length, and quantitative analyses have found only weak relationships between CDR3 length and the depth or accessibility of the recognized epitope (Gordon et al., 2023; Myung et al., 2023). Indeed, rather than “finger like” projections that extend outward toward antigen, longer VHH CDR3 loops frequently adopt compact conformations that pack against the VHH framework (Gordon et al., 2023; Zhang et al., 2025). Together with the diversity of VHH paratope architectures and contributions from framework residues (Wang et al., 2024), these findings suggest that recognition of concave epitopes depends on the many factors and not simply CDR3 length alone. One such factor may be closeness of approach: with only a single V domain and 3 CDR loops instead of 6, VHH paratopes have smaller diameters at their base, thereby permitting increased physical proximity of the CDRs to some types of epitopes regardless of their length (Henry and MacKenzie, 2018).

Nevertheless, relatively few studies have directly compared structurally characterized Fab and VHH binders recognizing the same concave epitope. Such comparisons provide an opportunity to examine whether VHHs possess a structural advantage in accessing recessed epitopes, or whether conventional antibodies can accommodate similar epitope geometries through alternative binding orientations and paratope interactions. The MBP-binding antibodies examined here provide a useful example of a case where both a Fab and several VHHs recognize the same epitope. Mal-VHH recognizes an epitope centered within the maltose-binding site of MBP consistent with the notion that VHHs preferentially bind concave surfaces. However, at least one Fab (sAB-70, 5BK1) recognizes the same region of MBP, with considerable epitope overlap. In this example recognition of the concave ligand-binding pocket cannot be explained by to a special structural or immunologic property of VHHs.

## Acknowledgements

Research reported in this publication was supported by the National Institutes of Health under award number 1S10GM154208-01.

## Data availability

The structure of Mal-VHH in complex with MBP has been deposited in RCSB accession number 40HZ. Additional data will be made available on request.

## References

Ahmed, A.M., Brooks, C.L., 2022. X-ray Crystal Structure Analysis of VHH-Protein Antigen Complexes. Methods Mol Biol 2446, 513–530. 10.1007/978-1-0716-2075-5_26

Baral, T.N., MacKenzie, R., Arbabi Ghahroudi, M., 2013. Single-domain antibodies and their utility. Curr Protoc Immunol 103, 2.17.1-2.17.57. 10.1002/0471142735.im0217s103

Casañal, A., Lohkamp, B., Emsley, P., 2020. Current developments in Coot for macromolecular model building of Electron Cryo-microscopy and Crystallographic Data. Protein Sci 29, 1069–1078. 10.1002/pro.3791

Chinellato, M., Franzin, E., Vascon, F., Koenig, P.-A., Schmidt, F.I., Pontisso, P., Cendron, L., 2026. A Picomolar MBP-Binding Nanobody for Target Enrichment and Modular Complex Engineering. ACS Bio & Med Chem Au 6, 323–328. 10.1021/acsbiomedchemau.6c00053

De Genst, E., Silence, K., Decanniere, K., Conrath, K., Loris, R., Kinne, J., Muyldermans, S., Wyns, L., 2006. Molecular basis for the preferential cleft recognition by dromedary heavy-chain antibodies. Proc Natl Acad Sci U S A 103, 4586–4591. 10.1073/pnas.0505379103

Desmyter, A., Transue, T.R., Ghahroudi, M.A., Thi, M.H., Poortmans, F., Hamers, R., Muyldermans, S., Wyns, L., 1996. Crystal structure of a camel single-domain VH antibody fragment in complex with lysozyme. Nat Struct Biol 3, 803–811. 10.1038/nsb0996-803

Ferenci, T., Klotz, U., 1978. Affinity chromatographic isolation of the periplasmic maltose binding protein of Escherichia coli. FEBS Lett 94, 213–217. 10.1016/0014-5793(78)80940-5

Gordon, G.L., Capel, H.L., Guloglu, B., Richardson, E., Stafford, R.L., Deane, C.M., 2023. A comparison of the binding sites of antibodies and single-domain antibodies. Frontiers in Immunology Volume 14–2023.

Henry, K.A., Hussack, G., Collins, C., Zwaagstra, J.C., Tanha, J., MacKenzie, C.R., 2016. Isolation of TGF-β-neutralizing single-domain antibodies of predetermined epitope specificity using next-generation DNA sequencing. Protein Eng Des Sel 29, 439–443. 10.1093/protein/gzw043

Henry, K.A., MacKenzie, C.R., 2018. Antigen recognition by single-domain antibodies: structural latitudes and constraints. MAbs 10, 815–826. 10.1080/19420862.2018.1489633

Huh, I., Gene, R., Kumaran, J., MacKenzie, C.R., Brooks, C.L., 2014. In situ proteolysis, crystallization and preliminary X-ray diffraction analysis of a VHH that binds listeria internalin B. Acta Crystallogr F Struct Biol Commun 70, 1532–1535. 10.1107/S2053230X1402010X

King, M.T., Huh, I., Shenai, A., Brooks, T.M., Brooks, C.L., 2018. Structural basis of V(H)H-mediated neutralization of the food-borne pathogen Listeria monocytogenes. J Biol Chem 293, 13626– 13635. 10.1074/jbc.RA118.003888

Krissinel, E., Henrick, K., 2007. Inference of Macromolecular Assemblies from Crystalline State. Journal of Molecular Biology 372, 774–797. 10.1016/j.jmb.2007.05.022

Lefranc, M.-P., Giudicelli, V., Kaas, Q., Duprat, E., Jabado-Michaloud, J., Scaviner, D., Ginestoux, C., Clément, O., Chaume, D., Lefranc, G., 2005. IMGT, the international ImMunoGeneTics information system. Nucleic Acids Res 33, D593–597. 10.1093/nar/gki065

Lénon, M., Ke, N., Ren, G., Meuser, M.E., Loll, P.J., Riggs, P., Berkmen, M., 2021. A useful epitope tag derived from maltose binding protein. Protein Science 30, 1235–1246. 10.1002/pro.4088

Liebschner, D., Afonine, P.V., Baker, M.L., Bunkóczi, G., Chen, V.B., Croll, T.I., Hintze, B., Hung, L.W., Jain, S., McCoy, A.J., Moriarty, N.W., Oeffner, R.D., Poon, B.K., Prisant, M.G., Read, R.J., Richardson, J.S., Richardson, D.C., Sammito, M.D., Sobolev, O.V., Stockwell, D.H., Terwilliger, T.C., Urzhumtsev, A.G., Videau, L.L., Williams, C.J., Adams, P.D., 2019. Macromolecular structure determination using X-rays, neutrons and electrons: recent developments in Phenix. Acta Crystallogr D Struct Biol 75, 861–877. 10.1107/S2059798319011471

Lo, A.W.H., Moonens, K., De Kerpel, M., Brys, L., Pardon, E., Remaut, H., De Greve, H., 2014. The molecular mechanism of Shiga toxin Stx2e neutralization by a single-domain antibody targeting the cell receptor-binding domain. J Biol Chem 289, 25374–25381. 10.1074/jbc.M114.566257

Lowden, M.J., Lei, E.K., Hussack, G., Henry, K.A., 2023. Applications of High-Throughput DNA Sequencing to Single-Domain Antibody Discovery and Engineering. Methods Mol Biol 2702, 489–540. 10.1007/978-1-0716-3381-6_26

Mascarenhas, N.M., Kästner, J., 2013. How maltose influences structural changes to bind to maltose-binding protein: results from umbrella sampling simulation. Proteins 81, 185–198. 10.1002/prot.24174

Mukherjee, S., Griffin, D.H., Horn, J.R., Rizk, S.S., Nocula-Lugowska, M., Malmqvist, M., Kim, S.S., Kossiakoff, A.A., 2018. Engineered synthetic antibodies as probes to quantify the energetic contributions of ligand binding to conformational changes in proteins. Journal of Biological Chemistry 293, 2815–2828. 10.1074/jbc.RA117.000656

Muyldermans, S., 2021. Applications of Nanobodies. Annu Rev Anim Biosci 9, 401–421. 10.1146/annurev-animal-021419-083831

Muyldermans, S., 2013. Nanobodies: natural single-domain antibodies. Annu Rev Biochem 82, 775–797. 10.1146/annurev-biochem-063011-092449

Myung, Y., Pires, D.E.V., Ascher, D.B., 2023. Understanding the complementarity and plasticity of antibody-antigen interfaces. Bioinformatics 39. 10.1093/bioinformatics/btad392

Quiocho, F.A., Spurlino, J.C., Rodseth, L.E., 1997. Extensive features of tight oligosaccharide binding revealed in high-resolution structures of the maltodextrin transport/chemosensory receptor. Structure 5, 997–1015. 10.1016/s0969-2126(97)00253-0

Rizk, S.S., Paduch, M., Heithaus, J.H., Duguid, E.M., Sandstrom, A., Kossiakoff, A.A., 2011. Allosteric control of ligand-binding affinity using engineered conformation-specific effector proteins. Nat Struct Mol Biol 18, 437–442. 10.1038/nsmb.2002

Saberianfar, R., Chin-Fatt, A., Scott, A., Henry, K.A., Topp, E., Menassa, R., 2019. Plant-Produced Chimeric V(H)H-sIgA Against Enterohemorrhagic E. coli Intimin Shows Cross-Serotype Inhibition of Bacterial Adhesion to Epithelial Cells. Front Plant Sci 10, 270. 10.3389/fpls.2019.00270

Sharff, A.J., Rodseth, L.E., Spurlino, J.C., Quiocho, F.A., 1992. Crystallographic evidence of a large ligand-induced hinge-twist motion between the two domains of the maltodextrin binding protein involved in active transport and chemotaxis. Biochemistry 31, 10657–10663. 10.1021/bi00159a003

Spurlino, J.C., Lu, G.Y., Quiocho, F.A., 1991. The 2.3-A resolution structure of the maltose- or maltodextrin-binding protein, a primary receptor of bacterial active transport and chemotaxis. J Biol Chem 266, 5202–5219. 10.2210/pdb1mbp/pdb

Telmer, P.G., Shilton, B.H., 2003. Insights into the conformational equilibria of maltose-binding protein by analysis of high affinity mutants. J Biol Chem 278, 34555–34567. 10.1074/jbc.M301004200

Togtema, M., Hussack, G., Dayer, G., Teghtmeyer, M.R., Raphael, S., Tanha, J., Zehbe, I., 2019. Single-Domain Antibodies Represent Novel Alternatives to Monoclonal Antibodies as Targeting Agents against the Human Papillomavirus 16 E6 Protein. Int J Mol Sci 20. 10.3390/ijms20092088

Wang, X., Zhang, L., Zhang, Y., Li, J., Xu, W., Zhu, W., 2024. Distinct types of VHHs in Alpaca. Frontiers in Immunology Volume 15–2024. 10.3389/fimmu.2024.1447212

Waugh, D.S., 2016a. The remarkable solubility-enhancing power of Escherichia coli maltose-binding protein. Postepy Biochem 62, 377–382.

Waugh, D.S., 2016b. Crystal structures of MBP fusion proteins. Protein Sci 25, 559–571. 10.1002/pro.2863

Winter, G., Lobley, C.M.C., Prince, S.M., 2013. Decision making in xia2. Acta Crystallogr D Biol Crystallogr 69, 1260–1273. 10.1107/S0907444913015308

Zavrtanik, U., Lukan, J., Loris, R., Lah, J., Hadži, S., 2018. Structural Basis of Epitope Recognition by Heavy-Chain Camelid Antibodies. J Mol Biol 430, 4369–4386. 10.1016/j.jmb.2018.09.002

Zhang, L., Yang, T., Zhang, Y., Yan, J., Li, J., Xu, W., Zhu, W., Wang, X., 2025. Comparative analysis of CDR3 length-dependent patterns in VHHs. Frontiers in Immunology Volume 16–2025.

Zimmermann, I., Egloff, P., Hutter, C.A., Arnold, F.M., Stohler, P., Bocquet, N., Hug, M.N., Huber, S., Siegrist, M., Hetemann, L., Gera, J., Gmür, S., Spies, P., Gygax, D., Geertsma, E.R., Dawson, R.J., Seeger, M.A., 2018. Synthetic single domain antibodies for the conformational trapping of membrane proteins. Elife 7. 10.7554/eLife.34317

