## Supplementary material for "Structural convergence among VHHs and Fab fragments recognizing the ligand-binding pocket of maltose-binding protein": Supplemtal Figure 1 and Table 1

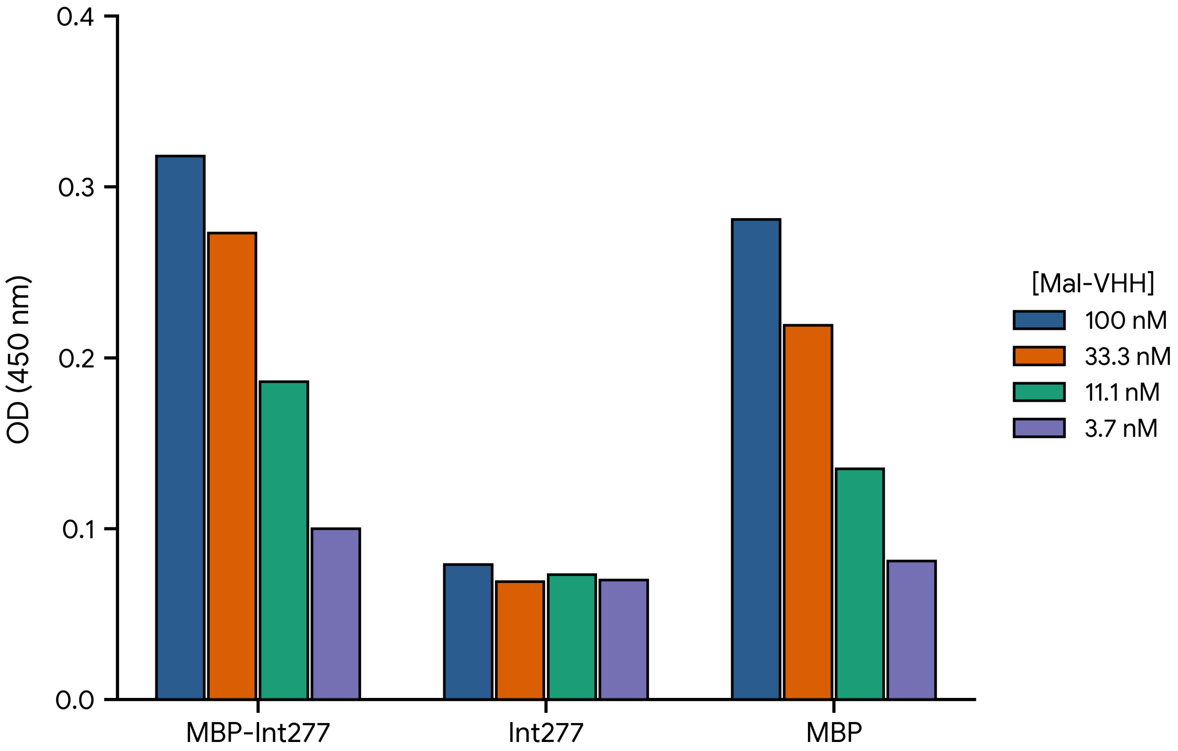


**Figure S1. Evaluation of Mal-VHH binding to MBP-Int277, Int277 and MBP by ELISA.** Binding of serially diluted Mal-VHH to the indicated microplate-adsorbed proteins was detected using HRP-conjugated rabbit anti-$His_6$ antibody. Binding was similar to MBP-Int277 and MBP while no binding was observed to Int277.

### Supplementary Table S1

#### PISA calculated contacts and residue burial at the VHHMal–MBP interface

The PISA-calculated interface comprises 28 VHHMal residues (chain B) and 39 MBP residues (chain A), with buried surface areas of 1,211.0 $Å^2$ and 1,077.8 $Å^2$, respectively. Part A lists all polar contacts reported in the PISA export; parts B and C list all residues with nonzero buried surface area.

##### A Hydrogen bonds and salt bridges

| Interaction | VHHMal residue | Atom | MBP residue | Atom | Distance (Å) |
| --- | --- | --- | --- | --- | --- |
| Hydrogen bond | Thr28 | O | Arg344 | HH21 | 2.395 |
| Hydrogen bond | Thr30 | H | Glu153 | OE2 | 1.976 |
| Hydrogen bond | Ser53 | HG | Asp209 | OD2 | 2.358 |
| Hydrogen bond | Asn73 | HD22 | Gln152 | OE1 | 2.112 |
| Hydrogen bond | Ala74 | O | Thr345 | HG1 | 2.446 |
| Hydrogen bond | Gly103 | H | Asp14 | OD2 | 2.227 |
| Hydrogen bond | Ile105 | H | Glu111 | OE1 | 1.839 |
| Hydrogen bond | Ala106 | H | Glu111 | OE2 | 2.082 |
| Hydrogen bond | Arg110 | HH22 | Asn12 | OD1 | 2.314 |
| Hydrogen bond | Glu111 | O | Lys42 | HZ1 | 1.984 |
| Salt bridge | Gln1 | N | Glu45 | OE1 | 3.080 |
| Salt bridge | Gln1 | N | Glu45 | OE2 | 2.841 |
| Salt bridge | Arg110 | NE | Glu44 | OE1 | 3.312 |
| Salt bridge | Arg110 | NE | Glu44 | OE2 | 2.716 |
| Salt bridge | Arg110 | NH2 | Glu44 | OE1 | 2.735 |
| Salt bridge | Arg110 | NH2 | Glu44 | OE2 | 3.600 |

#### B VHHMal interface residues

Chain B; 28 residues with BSA > 0 $Å^2$. Rows follow the residue numbering in the structural model.

| Residue | ASA ($Å^2$) | BSA ($Å^2$) | PISA polar contacts |
| --- | --- | --- | --- |
| Gln1 | 127.1 | 62.3 | S |
| Val2 | 50.5 | 13.1 | — |
| Arg26 | 75.1 | 13.7 | — |
| Ser27 | 27.5 | 11.8 | — |
| Thr28 | 124.6 | 98.0 | H |
| Phe29 | 66.0 | 63.1 | — |
| Thr30 | 49.2 | 42.0 | H |
| Asn32 | 29.0 | 1.1 | — |
| Ser52 | 29.9 | 0.3 | — |
| Ser53 | 63.6 | 46.3 | H |
| Ser54 | 105.7 | 54.3 | — |
| Asp72 | 41.8 | 0.1 | — |
| Asn73 | 87.5 | 67.1 | H |
| Ala74 | 100.5 | 88.3 | H |
| Lys75 | 129.2 | 15.2 | — |
| Asn76 | 24.8 | 15.5 | — |
| Trp101 | 134.9 | 105.3 | — |
| Ala102 | 99.1 | 24.8 | — |
| Gly103 | 81.6 | 50.7 | H |
| Ser104 | 31.5 | 30.8 | — |
| Ile105 | 173.7 | 160.5 | H |
| Ala106 | 77.9 | 55.6 | H |
| Pro108 | 54.5 | 40.2 | — |
| Arg109 | 128.9 | 1.6 | — |
| Arg110 | 131.0 | 105.8 | HS |
| Glu111 | 86.6 | 17.8 | H |
| Tyr112 | 47.1 | 25.4 | — |
| Trp113 | 110.2 | 0.3 | — |

H denotes participation in a PISA-reported hydrogen bond, S denotes a salt bridge, and HS denotes both. A dash indicates no polar-contact flag and does not exclude nonpolar contacts.

#### C MBP interface residues

Chain A; 39 residues with BSA > 0 $Å^2$. Rows follow the residue numbering in the structural model.

| Residue | ASA ($Å^2$) | BSA ($Å^2$) | PISA polar contacts |
| --- | --- | --- | --- |
| Asn12 | 47.7 | 29.3 | H |
| Asp14 | 86.4 | 52.8 | H |
| Lys15 | 51.8 | 35.7 | — |
| Asp41 | 74.3 | 0.8 | — |
| Lys42 | 143.0 | 81.0 | H |
| Leu43 | 0.1 | 0.1 | — |
| Glu44 | 27.8 | 20.9 | S |
| Glu45 | 81.4 | 35.4 | S |
| Trp62 | 52.1 | 30.4 | — |
| Ala63 | 39.0 | 32.4 | — |
| Asp65 | 47.1 | 6.4 | — |
| Arg66 | 84.1 | 31.9 | — |
| Ala109 | 7.1 | 7.0 | — |
| Val110 | 2.5 | 0.4 | — |
| Glu111 | 73.5 | 66.8 | H |
| Asn150 | 9.3 | 3.9 | — |
| Gln152 | 55.0 | 38.7 | H |
| Glu153 | 55.1 | 52.9 | H |
| Pro154 | 1.0 | 0.7 | — |
| Tyr155 | 39.1 | 38.4 | — |
| Phe156 | 15.5 | 13.4 | — |
| Asp207 | 108.2 | 2.2 | — |
| Asp209 | 41.8 | 40.6 | H |
| Tyr210 | 65.6 | 45.5 | — |
| Ser211 | 66.7 | 18.4 | — |
| Ile212 | 86.9 | 20.2 | — |
| Trp230 | 113.2 | 86.7 | — |
| Gly260 | 10.2 | 9.2 | — |
| Val261 | 0.2 | 0.2 | — |
| Leu262 | 23.0 | 16.3 | — |
| Leu299 | 22.5 | 6.0 | — |
| Met330 | 26.6 | 21.0 | — |
| Ser337 | 79.3 | 14.4 | — |
| Trp340 | 62.6 | 47.8 | — |
| Tyr341 | 169.2 | 13.0 | — |
| Arg344 | 98.8 | 92.2 | H |
| Thr345 | 66.5 | 23.2 | H |
| Ile348 | 62.2 | 35.3 | — |
| Asn349 | 25.7 | 6.1 | — |

H denotes participation in a PISA-reported hydrogen bond, S denotes a salt bridge, and HS denotes both. A dash indicates no polar-contact flag and does not exclude nonpolar contacts.

The rounded MBP residue BSA values sum to 1,077.6 $Å^2$; the PISA interface summary reports 1,077.8 $Å^2$.
